# Activation of endogenous retroviruses characterized the placental diversification across mammals

**DOI:** 10.64898/2026.12.06.771812

**Authors:** Xupeng Bi, Jing Liang, Yuchen Sun, Yanlin Lu, Guojie Zhang, Xin Li

## Abstract

Mammalian placentae display remarkable structural diversity, spanning hemochorial, endotheliochorial, and epitheliochorial placentation, while maintaining conserved roles in maternal-fetal nutrient and waste exchange. Despite this shared physiology, the gene regulatory programs underlying placental morphological divergence remain poorly characterized. Here, we conduct a comprehensive transcriptomic comparison of endogenous retroviruses (ERVs) in mid-gestation placentas from six mammalian species representing all three placentation types. We demonstrate hemochorial and endotheliochorial species require their top 27%-46% of ERVs to generate 80% of total placental ERV transcripts, whereas epitheliochorial species reach this identical expression threshold with fewer than 4% of their ERV genes. We identified numerous lineage-specific and conserved highly expressed placental ERVs. Notably, most of these elements integrated into genomes after the Cretaceous-Paleogene (K-Pg) boundary across most species, apart from humans and tree shrews. Humans recruit ERVs inserted both before and after the K-Pg boundary for placentation, whereas tree shrews only employ ERVs originating from pre-K-Pg insertions. We further annotated protein-coding genes neighboring these highly expressed ERVs and found most of these adjacent genes are functionally associated with placental development, such as *ERVW-1*, *ERVV-1* and pregnancy-specific glycoprotein (PSG) family. We further validated that RLTR9A4, the most highly transcribed ERV in mouse placentae, acts as an enhancer of the mouse *Pappa2* gene. Overall, our results reveal that ERVs serve as both conserved and lineage-specific regulatory modulators and likely facilitated the evolutionary innovation and diversification of mammalian placenta.

## Introduction

The chorioallantoic placenta represents a defining evolutionary innovation of eutherian mammals and constitutes the structural foundation for maternal-fetal physiological exchange throughout pregnancy (Carter and Enders 2004; Roberts et al. 2016). Although its core physiological functions are broadly conserved, placental architecture is remarkably diverse. Based on the number of tissue layers separating maternal and fetal circulation, placentas are classified as epitheliochorial (e.g., pigs and goats), endotheliochorial (e.g., carnivores such as dogs and cats), and hemochorial (e.g., primates and rodents), reflecting a gradient of trophoblast invasiveness (Carter and Enders 2004) (Fig. 1a). Phylogenetic reconstructions further suggest the last common eutherian ancestor most likely possessed a deeply invasive hemochorial placenta, whereas less invasive epitheliochorial placentation arose secondarily and independently in multiple lineages (Wildman et al. 2006; Elliot and Crespi 2009), an evolutionary lability widely attributed to selective pressures of parent-offspring conflict (Haig 1993). Considerable progress has been made in identifying molecular drivers of placental evolution, including rapidly evolving transcription factors, imprinted genes, and lineage-specific gene-family expansions such as the pregnancy-specific glycoproteins (Rawn and Cross 2008; Lynch et al. 2011; Stadtmauer et al. 2025; Tan et al. 2026). Nevertheless, the contribution of repetitive elements, and transposable elements in particular, to the regulatory rewiring underlying placental diversification has only recently begun to be appreciated (Lynch et al. 2011; Chuong et al. 2016).

**Figure 1.**
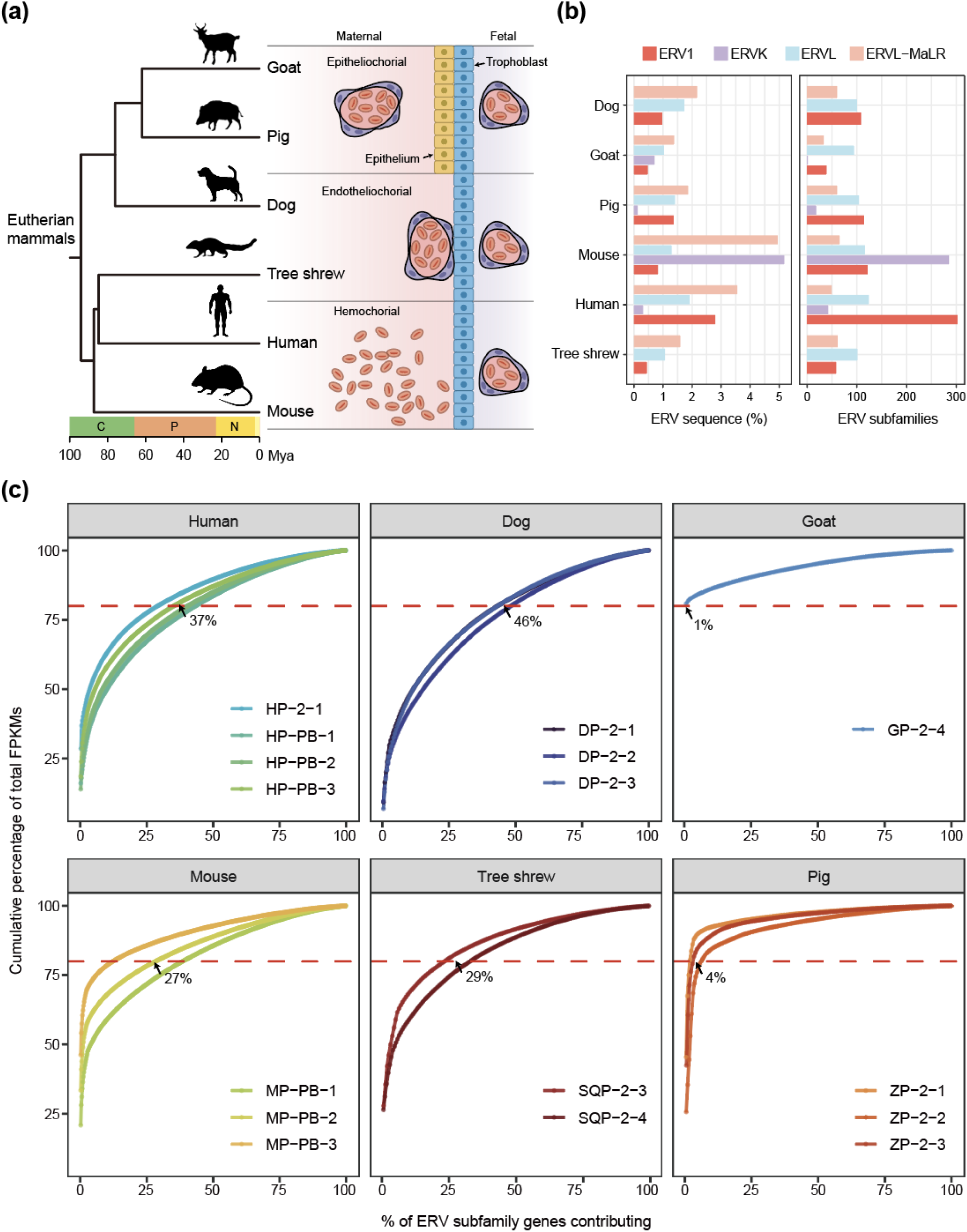
Placental structural diversity and genome-wide ERV profiles across mammalian species. (a) Schematic illustration of the three canonical mammalian placental subtypes, including epitheliochorial, endotheliochorial, and hemochorial placentas, depicting distinct structural architectures and interfacial tissue arrangements at the maternal-fetal boundary. The phylogeny of six mammalian relationships was obtained from TimeTree database, with major geological periods labelled along the bottom axis in chronological order: Cretaceous, Paleogene, Neogene and Quaternary. (b) Genome-wide ERV proportional content across the six mammalian species, showing variable ERV genomic occupancy among different lineages. (c) Cumulative percentage of total FPKMs of ERV subfamily in each sample, starting with the ERV gene with the highest expression. Red dashed line indicates the threshold corresponding to 80% of the total ERV transcripts. The numbers indicated by arrows denote the mean values of samples reaching this threshold.

Endogenous retroviruses (ERVs), a major subclass of transposable elements, are genomic remnants of ancient retroviral infections that integrated into vertebrate germlines millions of years ago and have since been vertically transmitted across generations. They are increasingly recognized as important contributors to placental innovation (Lavialle et al. 2013; Imakawa et al. 2015). Once integrated, ERVs have been repeatedly co-opted to serve both protein-coding and regulatory functions in placental tissues. At the protein level, syncytins are fusogenic envelope proteins derived from ERV env genes that mediate trophoblast fusion and contribute to immune tolerance (Mi et al. 2000; Blaise et al. 2003; Dupressoir et al. 2009; Dupressoir et al. 2011). Other ERV-derived genes, including the imprinted *PEG10* and *PEG11*/*RTL1*, are essential for placental formation and maintenance of the fetal capillary network, respectively (Ono et al. 2006; Sekita et al. 2008). At the regulatory level, ERV insertions can remodel placental gene-regulatory networks as cis-regulatory elements. In anthropoid primates, THE1B drives corticotropin-releasing hormone expression through interaction with DLX3 and influences gestational length (Dunn-Fletcher et al. 2018). In humans, MER41 elements have dispersed interferon-inducible enhancers that shape innate immune gene regulation (Chuong et al. 2016). In mice, RLTR13D5 copies function as trophoblast stem-cell-specific enhancers marked by H3K4me1 and H3K27ac and bound by the core trophoblast transcription factors Cdx2, Eomes, and Elf5 (Chuong et al. 2013). Together, these examples illustrate that ERVs can contribute to placental development through both encoded products and embedded regulatory sequences.

Comparative studies have begun to reveal how this ERV-mediated regulation varies across mammals. The syncytin family provides a prominent example, as distinct env-derived fusogenic genes have been captured repeatedly and independently in primates, rodents, lagomorphs, carnivores, and ruminants, reflecting convergent recruitment of unrelated retroviruses for trophoblast fusion (Cornelis et al. 2012; Lavialle et al. 2013; Imakawa et al. 2015). This pattern supports the baton-pass model, in which successive waves of ERV endogenization may replace earlier fusogenic elements and contribute to ongoing placental diversification (Imakawa et al. 2015). Parallel comparative epigenomic work has shown that ERV-derived enhancers can rewire trophoblast gene-regulatory networks in a species-specific manner, both between rodents (Chuong et al. 2013) and within the human lineage (Frost et al. 2023). Despite these advances, mechanistic dissection of ERV function in placentation remains heavily concentrated in hemochorial models, especially human and mouse. A systematic comparison across placental types is still lacking, leaving open how ERV repertoires differ in endotheliochorial and epitheliochorial placentas, how old the transcriptionally deployed elements are in each lineage, and how conserved versus lineage-specific ERV regulation is distributed across placental morphologies.

To address this gap, we integrated transcriptional profiling to systematically characterize ERV-mediated regulatory landscapes across six mammals encompassing all three placental morphologies. We show that ERV content, expression patterns, evolutionary age, and regulatory potential differ markedly among placental types, and that both conserved and lineage-specific ERV-driven gene networks shape trophoblast function. Together, our findings provide mechanistic insight into how ERVs have contributed to the structural and functional diversification of mammalian placentas.

## Results

### ERV genomic content and transcriptional activation diverge across placental types

ERVs are classified into four main groups, including ERV1, ERVK, ERVL and ERVL-MaLR according to the Repbase database (Bao et al. 2015). Comparative genome analyses across mammals revealed pronounced heterogeneity in both the genomic proportion and copy number of ERVs among species (Fig.1b, Fig.S1), consistent with their proposed role as active regulatory elements facilitating the rapid evolution of the placenta (Chuong et al. 2013; Chuong 2013). Species with a hemochorial placenta, including human and mouse, exhibited markedly elevated ERV content relative to mammals with less invasive placentation. ERVs accounted for approximately 8.6% of the human genome and 12.2% of the mouse genome, with both species harboring more than 500 ERV subfamilies (Fig.1b, Fig.S1). In contrast, species with endotheliochorial and epitheliochorial architectures displayed substantially lower and more uniform ERV representation, with ERVs occupying only ∼3–4% of the genome and comprising ∼200– 300 subfamilies. Group-level ERV composition further distinguished the two hemochorial species from one another. Human genomes were preferentially enriched for ERV1 elements, whereas mouse genomes showed a disproportionately high representation of ERVK elements, and variation among the remaining ERV groups was comparatively modest (Fig. 1b; supplementary table S1). Collectively, these findings indicate ERV expansion is associated with more invasive placental architectures, and hemochorial lineages can diverge substantially in the relative abundance of specific ERV groups, underscoring both the quantitative and compositional dimensions of ERV-mediated genomic remodeling during placental diversification in mammals.

To assess the functional relevance of ERVs during placental development, we profiled ERV transcription by RNA-seq in mid-gestation placentas from six mammalian species representing all three placental types. ERV subfamilies were widely transcribed across species, with an average of 81.63% showing detectable expression (Fig. S2). After ranking subfamilies by expression level, we found marked differences among placental types in the cumulative fraction required to account for 80% of total ERV expression. In epitheliochorial species (goat and pig), the top 1 to 4% of subfamilies contributed over 80% of all ERV-derived transcripts (Fig. 1c), whereas hemochorial and endotheliochorial species required 27 to 46% of subfamilies to reach the same threshold. Together, these results suggest epitheliochorial placentation relies on a small set of highly expressed ERVs, whereas more invasive placental types recruit a broader and more evenly distributed repertoire.

### Lineage-specific and shared highly expressed ERV subfamilies across mammalian placentas

Given the crucial role of the established ERV expression profiles, we next sought to systematically identify highly expressed ERVs across six mammalian placentas by adopting a cumulative expression-based strategy. ERV subfamilies were ranked by descending expression level, and those cumulatively accounting for up to 80% of total ERV expression in pig and goat, or up to 50% in the other species, were defined as highly expressed. This approach identified a total of 146 highly expressed ERV subfamilies across the six species, including 58 in human, 44 in dog, 20 in mice, 13 in pig, 10 in tree shrew, and 1 in goat (Fig. 2, supplementary table S2). To assess the robustness of these findings, we further examined the consistency of highly expressed ERVs across biological replicates within each species. Notably, 81 of the 146 ERV subfamilies (55%) were supported by at least two independent biological replicates (Fig. S3), indicating these high-expression patterns reflect stable, biologically relevant transcriptional activity rather than stochastic variation, and may therefore mark ERVs with functionally significant roles in placental development.

**Figure 2.**
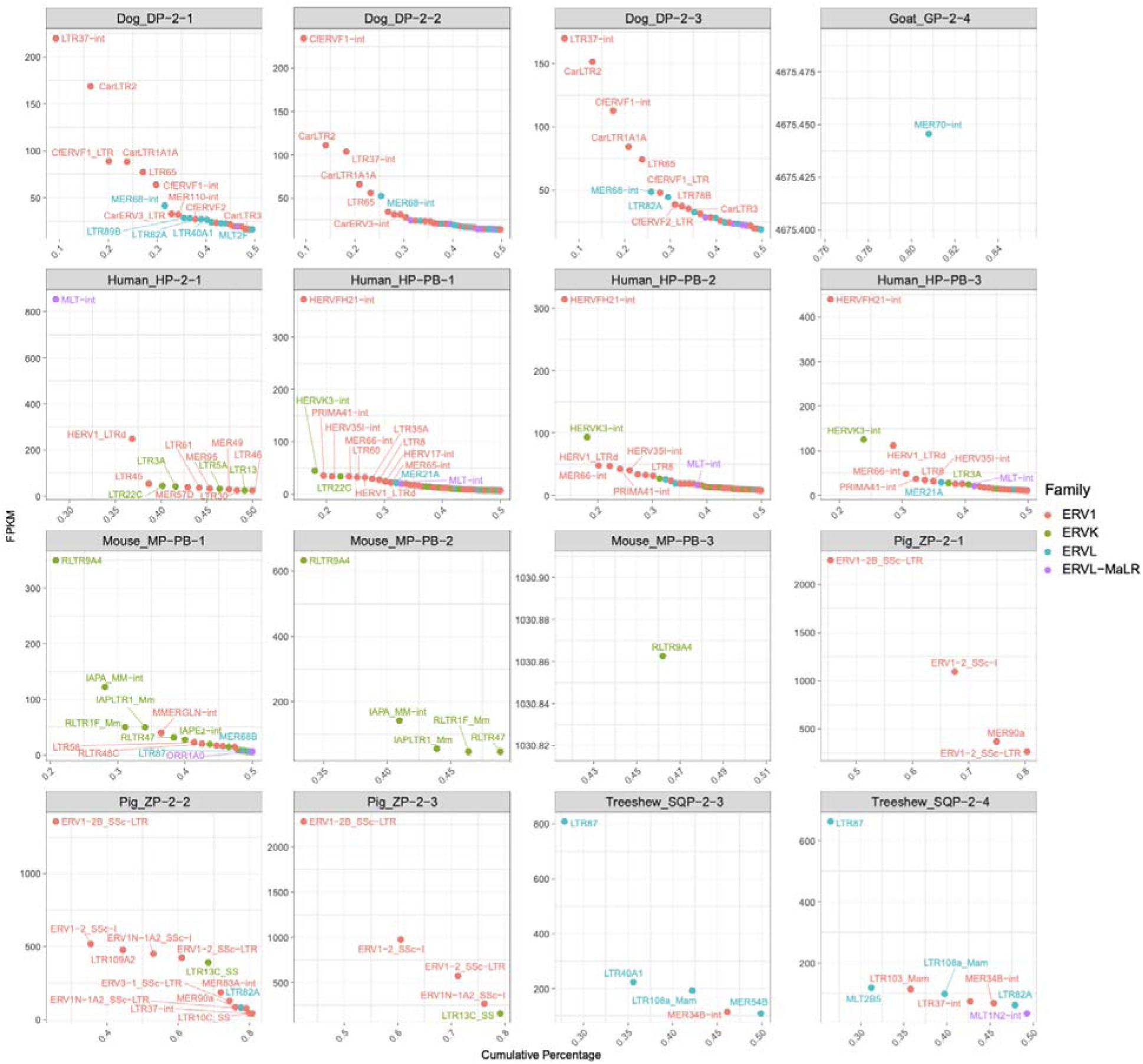
Highly expressed ERV subfamilies in mammalian placentas. The highly expressed ERV subfamilies in each species were quantified based on a cumulative expression threshold of 80% in pig and goat, or up to 50% in the other species.

Intriguingly, the repertoires of highly expressed ERVs diverged between species even when they shared same placental type (Fig. 2). Among the hemochorial species, humans and mice differ strikingly in their most prominently expressed ERV subfamilies, with HERVFH21-int dominant in humans and RLTR9A4 in mice. The two endotheliochorial species likewise diverged in their top-ranked elements, with dog highly expressing LTR37-int, CarLTR2 and CfERVF1-int while tree shrew dominated by LTR87. Among the epitheliochorial species, ERV1-2B_SSc-LTR predominated in pig versus MER70-int in goat. Despite this overall divergence, a subset of ERV subfamilies was recurrently highly expressed across species. Six ERVs (LTR37-int, LTR82A, LTR87, MER68B, LTR40A1, and MER34B-int) were shared as highly expressed elements by two or more species. Notably, this cross-species sharing was strongly structured by placental type. Dog and tree shrew, jointly accounted for four of the six shared elements (LTR37-int, LTR82A, LTR87, and LTR40A1) (supplementary table S3). The pronounced co-occurrence of highly expressed ERV subfamilies between dog and tree shrew is consistent with their common endotheliochorial morphology and points to partially conserved, ERV-associated regulatory programs operating in these lineages. Taken together, these results reveal both lineage-specific and shared features of placental ERV expression, underscoring the complex evolutionary dynamics of ERV co-option and their potential contributions to placental function and diversification.

### Highly expressed ERV subfamilies are driven by single dominant genomic loci

Given that each ERV subfamily typically comprises multiple copies dispersed across the genome, we quantified the expression contributed by individual copies to pinpoint the genomic loci underlying each highly expressed ERVs. Across the 146 highly expressed subfamilies, a single copy accounted on average for approximately 48.9% of total subfamily-level expression (Fig. S4a). This bias was even more pronounced among the most highly expressed ERV subfamilies, with the dominant copy contributing 69.7% of total expression across the top five subfamilies and up to 83.2% across the top three (Fig. S4a). Thus, the higher the expression level of an ERV subfamily, the more its transcription tends to be driven by a single genomic locus, pointing to locus-specific activation rather than coordinated activation of multiple dispersed copies.

To assess the consistency of these dominant loci, we next tested whether the highest-expressing copy of each ERV subfamily was shared among biological replicates of each species. The dominant copy was reproducible in 87.7% of subfamilies (128 out of 146), indicating that the high-expression signal originates from the same genomic locus across samples (Fig. S4b). A representative example is the mouse ERV subfamily RLTR9A4, which contains 35 annotated genomic copies, yet derives ∼99% of its total expression from a single copy (located in NC_000067.7: 158,807,355-158,807,739) in all biological replicates. Collectively, these findings show that highly expressed ERV subfamilies are typically driven by a singly transcriptionally active insertion, underscoring the central of locus-specific regulation in shaping placental ERV expression landscapes during placental development.

To explore the regulatory basis of this locus-specific activity, we examined chromatin accessibility at highly expressed ERV loci using ATAC-seq. Only 12.1% overlapped regions of detectable open chromatin, notably, these accessible loci were consistently among the most highly expressed subfamilies, indicating that chromatin accessibility is preferentially associated with the most transcriptionally active ERVs (Fig. S5). The other highly expressed ERV loci lack detectable accessibility signals likely reflects the repetitive and structurally complex nature of ERV sequences, which hampers the accurate mapping of short ATAC-seq reads.

### Pre- and post-K-Pg ERVs are differentially co-opted across placental mammals

The evolutionary history of a transposable element shapes its regulatory potential and contributes to species- and locus-specific variation in epigenetic regulation (Byun et al. 2013). To examine the ages of the ERVs deployed in each placenta, we estimated the insertion age of the dominant copy of each highly expressed ERV subfamily (i.e., the single locus contributing most of the subfamily’s expression), based on its sequence similarity to the corresponding consensus. The ages of highly expressed ERVs varied widely and, strikingly, did not track placental type (Fig. 3a). For instance, although dogs and tree shrews both form endotheliochorial placentas, dog preferentially deployed relatively young elements (median age 47.9 Mya, million years ago), whereas tree shrews express much older ERVs elements (median age 143.6 Mya) that predate the estimated radiation of placental mammals range from 105 to 120 Mya (Waddell et al. 2001; Springer et al. 2003). Despite these divergent insertion ages, dog and tree shrew repeatedly co-opted the same subfamilies, including LTR37-int, LTR82A, LTR40A1, and LTR87, indicating that endotheliochorial placentation constrains which ERV subfamilies are activated. When stratified by the Cretaceous-Paleogene (K-Pg) boundary (∼66 Mya), which marks the mass extinction that eliminated an estimated 75% of terrestrial and marine species and preceded the explosive radiation of placental mammals (Jones et al. 2023; Wilf et al. 2023), species-specific temporal patterns emerged. The highly expressed ERVs of pig, goat, dog, and mouse arose predominantly around or after the K-Pg boundary, whereas those of tree shrew were almost exclusively pre-K-Pg. Among hemochorial species, mouse predominantly deployed younger post-K-Pg ERVs, whereas the more deeply invasive human placenta drew on both pre- and post-K-Pg elements (spanning ∼5-130 Mya). This contrast suggests that ERV co-option is further shaped by lineage-specific placental elaboration, even among species sharing the same placental type.

**Figure 3.**
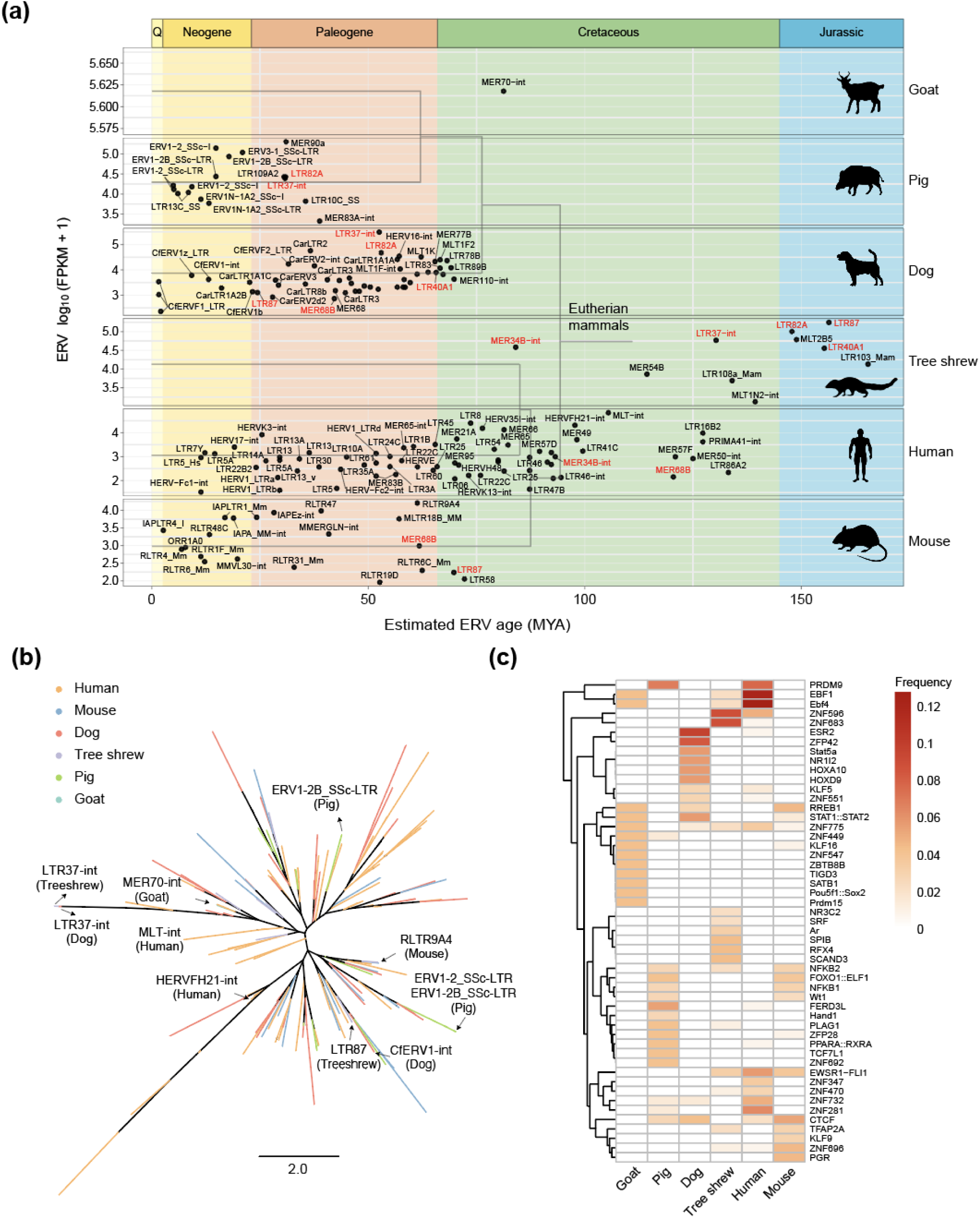
Evolutionary origins and regulatory features of highly expressed ERVs. (a) Estimated insertion ages of ERVs across all examined mammalian species. ERV integration events were stratified by species and aligned against the Cretaceous–Paleogene (K–Pg) boundary, illustrating the temporal evolutionary accumulation and age distribution of highly expressed placental ERVs. Within the same species, the names of certain ERV copies may appear multiple times because the genomic loci exhibiting the most significant high expression vary across different replicate samples. ERVs in red are shared by different species. (b) Phylogenetic clustering analysis of highly expressed ERVs revealing the evolutionary relatedness and lineage-specific clustering patterns of these transcriptionally active ERV subfamilies. (c) Top-ranked transcription factor binding motifs enriched within species-specific highly expressed ERV sequences. Motif scanning was performed across the highly expressed ERV sequences, and motifs with an FDR-corrected P-value of < 0.05 were considered significantly enriched.

To characterize the evolutionary relationships among highly expressed ERV subfamilies, we reconstructed phylogenetic trees across the six species using the dominant copy of each subfamily (Fig. 3b). Among endotheliochorial species, several highly expressed elements clustered together. LTR37-int copies highly expressed in both dog and tree shrew formed a shared clade, and dog CfERV1-int grouped closely with tree shrew LTR87. This pattern was not observed in epitheliochorial or hemochorial species, where highly expressed ERVs belonged to distinct and unrelated lineages (Fig. 3b). These results suggest that endotheliochorial placentas tend to recruit same ERV subfamilies through shared regulatory mechanisms, whereas other placental types have independently co-opted distinct ERV subfamilies.

### Regulatory potential and target genes of highly expressed ERVs

Given that ERVs can harbor transcription factor (TF) binding sites and thereby rewire host regulatory networks, we next characterized the regulatory potential of highly expressed ERV copies by performing motif scanning (Rebollo et al. 2012; Friedli and Trono 2015; Sakashita et al. 2020). At adjusted *P* value < 0.05, we identified 20-60 enriched motifs per species, approximately half of which were species-specific (Fig. S6). As a given motif may recur across multiple ERV loci, we ranked motifs by occurrence frequency and retained the top 10 per species (Fig. 3c). Human and tree shrew shared several high-frequency motifs, including those for EBF1 and EBF4, members of the Early B-cell Factor family that govern B-cell development (Lukin et al. 2008; Treiber et al. 2010). The placenta can establish a specialized immune microenvironment that recruits and modulates maternal immune cells such as B cells (Ding et al. 2022), these shared motifs may reflect conserved ERV-mediated immunoregulatory functions. In addition, motifs for C2H2 zinc-finger proteins (ZFPs) were broadly enriched across all six species (e.g., ZNF281, ZNF347, ZNF449, ZNF470, ZNF547, ZNF551, ZNF596, ZNF683, ZNF692, ZNF696, ZNF732, and ZNF775). As KRAB-domain C2H2 ZFPs are rapidly evolving regulators that shape gene-regulatory networks in mammals (Yang et al. 2017), their pervasive association with highly expressed ERVs points to a conserved ERV-ZFP regulatory axis in placental development.

We next examined the genes located nearest to the dominant copy of each highly expressed ERV subfamilies, motivated by the reported correlation between gene-ERV distance and preferential trophoblast expression across undifferentiated and differentiated states (Frost et al. 2023). In the hemochorial species, several ERV-proximal genes belonged to the pregnancy-specific glycoprotein (PSG) family (Fig. 4a, supplementary table S2). In human, ERVs including MER65-int, LTR22C, LTR13, and LTR16B2 were associated with *PSG3, PSG4, PSG5*, and *PSG6*. In mouse, MMVL30-int, RLTR6C_Mm, and RLTR47 with *Psg18* and *Psg25*. PSGs are secreted by trophoblasts into the maternal circulation and help establish maternal immune tolerance to the semi-allogeneic fetus (Martinez et al. 2013; Moore et al. 2022; Van Buren et al. 2024), so their ERV-associated expression may relate to features unique to human and mouse hemochorial placentation. In addition, the most highly expressed human ERV, HERVFH21-int, lay adjacent to *SCIN*, which encodes a calcium-dependent actin-severing and capping protein. Although SCIN is not a canonical placental marker, it has recently been implicated in cell proliferation and migration, and potentially in trophoblast invasion (Liu et al. 2016). Other human ERV-proximal genes, *ERVW-1, ERVV-1, ERVH48-1, COL6A2, BACE2*, and *DIO3*, have also established roles in trophoblast differentiation and placental development (Prats-Puig et al. 2017; Roberts et al. 2021; Suryawanshi et al. 2022). In mouse, the most prominent ERV, RLTR9A4, resided next to *Pappa2*, which encodes an insulin-like growth factor-binding protein protease abundantly expressed during pregnancy (Overgaard et al. 2001; Wang et al. 2009; Yan et al. 2010), while other mouse ERVs were linked to *Tfpi* and *Serpinb9*, genes involved in placental development and immune modulation (Kobayashi et al. 2023; Huang et al. 2024).

**Figure 4.**
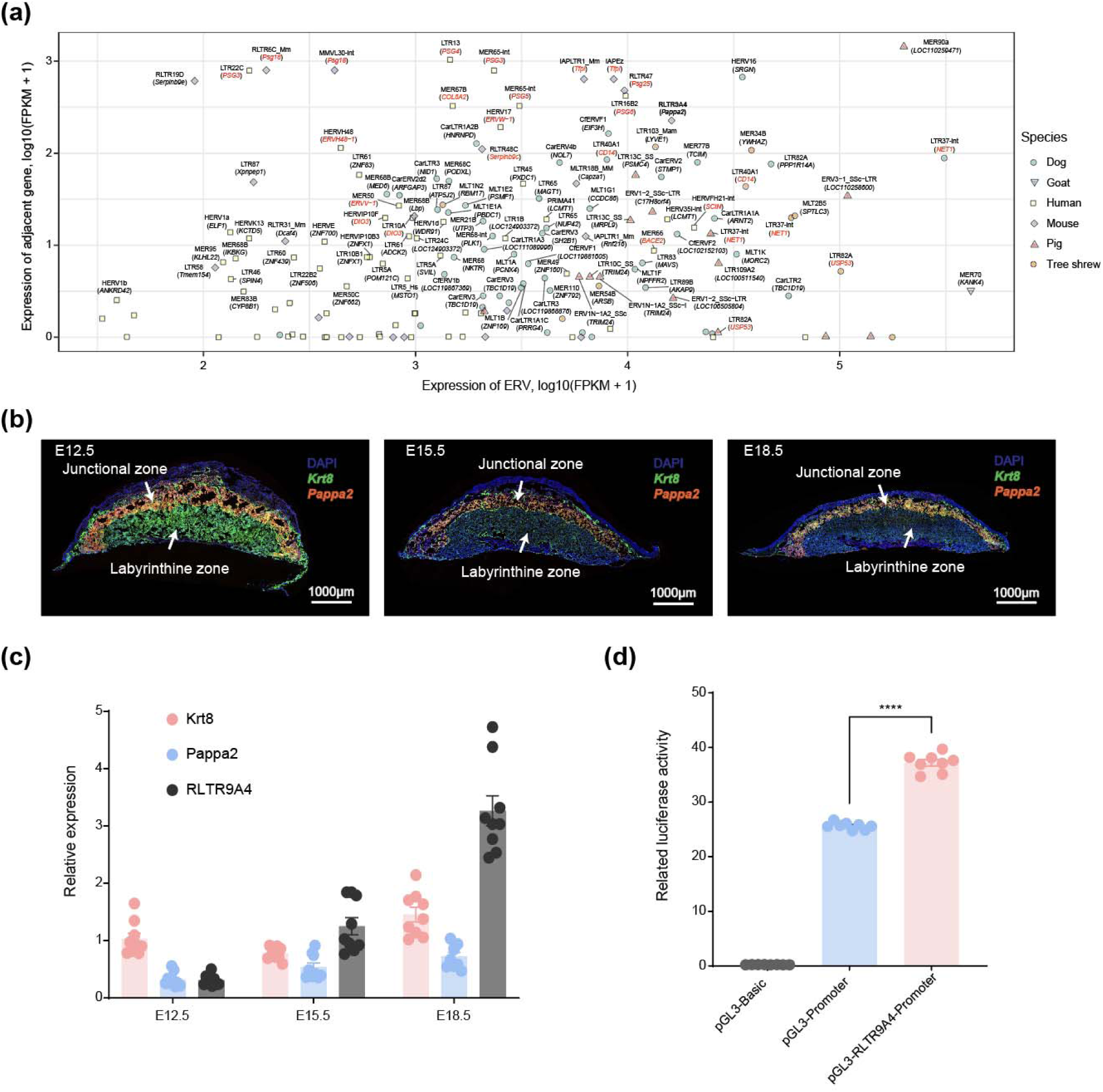
ERV-mediated regulation of adjacent target genes. (a) Schematic of ERV-gene regulatory relationships across species. Gene names shown in red denote the key genes focused on and discussed in this study. (b) HCR-FISH showing co-expression of RLTR9A4 and *Pappa2* in mouse placenta. (c) qPCR quantification of RLTR9A4 and *Pappa2* across developmental stages. (d) Dual-luciferase assay confirming enhancer activity of RLTR9A4. **** P< 0.0001.

In contrast, the genes proximal to highly expressed ERVs in the endotheliochorial and epitheliochorial species have remained comparatively understudied (Fig. 4a). In pigs and tree shrews, the most highly expressed ERVs (MER90a and LTR87) lay near genes of unknown function (*LOC110259471* and *LOC102471037*), whereas in goats the sole highly expressed ERV (MER70-int) was located near *KANK4*, whose overexpression has been linked to increased vessel caliber and blood perfusion, and may thus contribute to placentation (Zhang et al. 2022). Notably, we also identified ERV-gene relationships conserved across endotheliochorial and epitheliochorial species. A potential LTR37-int–*NET1* regulatory link was shared among pigs, dogs and tree shrews. *NET1* (also called *ARHGEF8*), a RhoA guanine-nucleotide exchange factor, governs cytoskeletal organization, cell proliferation and motility, and its dysregulation has been linked to preeclampsia (Luo et al. 2023). In pigs and tree shrews, *USP53*, essential for tight-junction formation and fetal growth, was under the regulatory control of LTR82A (Yang et al. 2022). In dogs and tree shrews, *CD14*, a core innate immune receptor expressed in placental macrophages that contributes critically to maternal-fetal immune tolerance, was a downstream target of LTR40A1 (Slaats et al. 2012; Mezouar et al. 2021). Collectively, these conserved ERV-gene relationships suggest that highly expressed ERVs in endotheliochorial and epitheliochorial species recurrently target genes involved in cytoskeletal organization, barrier integrity, and maternal-fetal immune interactions.

To validate the association between ERVs and their nearby genes, we focused on the most highly expressed mouse ERV, RLTR9A4, and its neighboring gene *Pappa2*, and visualize their spatial and temporal expression in placenta from timed-pregnant mice using hybridization chain reaction fluorescence in situ hybridization (HCR-FISH). *Pappa2* was strongly and specifically expressed in the junctional zone at embryonic days E12.5, E15.5 and E18.5 (Fig. 4b). By comparison, keratin 8 (*Krt8*), a canonical marker of placental barrier function, was expressed in both the junctional and labyrinthine zones, with its labyrinthine expression declining in late gestation (Jaquemar et al. 2003). The junctional-zone enrichment of *Pappa2* is consistent with an essential role in regulating fetal growth (Woods et al. 2018). Quantitative PCR in placental tissues across the three stages further showed that RLTR9A4 transcription increased significantly as gestation progressed, supporting a regulatory role during placental development (Fig. 4c, Fig. S7).

Because enhancers typically regulate genes within the same topologically associating domain (TAD) (Pachano et al. 2022), we examined published Hi-C data from mouse trophoblast stem cells and confirmed that RLTR9A4 and *Pappa2* reside within a shared TAD (Wang et al. 2018; Yu et al. 2026), consistent with a cis-regulatory interaction (Fig. S8). To test enhancer activity directly, we performed dual-luciferase reporter assays in HEK-293T cells: the pGL3-RLTR9A4-Promoter construct yielded significantly higher luciferase activity than the pGL3-Promoter control, confirming that RLTR9A4 functions as a potent enhancer (Fig. 4d). Together, these findings demonstrate that highly expressed ERVs act as enhancers of neighboring genes critical for placental development and also reveal both conserved and species-specific regulatory mechanisms underlying the pronounced divergence of placental phenotypes.

## Discussion

The mammalian placenta is the most anatomically diverse organ among eutherians, and transposable elements have long been proposed as a substrate for its rapid evolution (Lavialle et al. 2013; Chuong et al. 2017). By profiling ERVs across six species representing the three classical placental types, we found both the genomic burden of ERVs and the breadth of their transcription differed among placental types, being highest in hemochorial human and mouse and lowest in epitheliochorial pig and goat. Placental types further differed in how ERV transcriptional output was apportioned across subfamilies. Epitheliochorial placentas concentrated more than 80% of ERV output only in the top 1-5% of subfamilies, whereas hemochorial and endotheliochorial placentas engaged a broader repertoire. These patterns indicate that ERV activity is organized differently among placental types at multiple levels, from genomic content and transcriptional breadth to the number of subfamilies contributing to total ERV expression.

Despite these shared quantitative differences, anatomical convergence at the level of placental type did not require sequence convergence. Human and mouse reached comparable ERV content through different element groups, with ERV1 enriched in human and ERVK in mouse (Stocking and Kozak 2008; Vargiu et al. 2016). A central organizational principle emerging from our data is that placental type constrains which ERV subfamilies are recruited, whereas lineage-specific insertion history determines which copies dominate expression. The clearest example comes from the two endotheliochorial species. Dog and tree shrew displayed markedly divergent insertion ages for shared ERVs yet repeatedly co-opted the same subfamilies, including LTR37-int, LTR82A, LTR40A1, and LTR87, and phylogenetic analysis showed that their highly expressed elements clustered together. Convergent recruitment extended to associated gene programs. In both hemochorial species, highly expressed ERVs were recurrently positioned near PSG genes, although PSGs expanded independently in primates and rodents (McLellan et al. 2005; Moore and Dveksler 2014; Martinez et al. 2013), suggesting that hemochorial placentation repeatedly deploys ERVs toward a shared immunological function. Conserved ERV-gene modules were also detected in less invasive placental types, including LTR82A-*USP53*, LTR40A1-*CD14*, and LTR37-int-*NET1* in endotheliochorial and epitheliochorial species. Species within the same placental type nevertheless differed in their dominant ERV copies and neighboring genes. In mouse, RLTR9A4 lay adjacent to *Pappa2*, whereas in human other highly expressed ERVs were positioned near *SCIN*, *ERVW-1*, *ERVV-1*, *ERVH48-1*, *COL6A2*, *BACE2*, and *DIO3* (Prats-Puig et al. 2017; Roberts et al. 2021; Suryawanshi et al. 2022). Within highly expressed subfamilies, transcription was usually dominated by a single genomic copy rather than by many dispersed copies. This pattern is consistent with earlier reports showing that individual ERV loci can be co-opted for placental function, including ERVWE1/syncytin in the HERV-W family (Mi et al. 2000; Prudhomme et al. 2004). However, it remained unclear how general this locus-level bias is across placental mammals. Our cross-species analysis indicates that this locus-level skew is widespread rather than exceptional, and that family-level metrics may obscure the small number of insertions that actually drive placental transcription (Chuong et al. 2016; Chuong et al. 2017). Together, these results indicate that placental evolution reflects convergent recruitment of shared ERV subfamilies and gene programs within placental types, executed by lineage-specific dominant copies at individual loci.

ERV deployment was further organized around the K-Pg boundary (∼66 Mya), after which placental mammals radiated explosively (O’Leary et al. 2013; Jones et al. 2023; Wilf et al. 2023). Tree shrew relied almost exclusively on pre-K-Pg insertions, whereas pig, goat, dog, and mouse predominantly deployed post-K-Pg elements, consistent with recurrent domestication of successive ERV waves over evolutionary time (Lavialle et al. 2013; Imakawa et al. 2015). ERV age was nevertheless decoupled from placental type, as dog and tree shrew converged on the same subfamilies despite deploying copies of vastly different ages, paralleling the repeated and independent capture of syncytin env genes across mammals (Dupressoir et al. 2009; Cornelis et al. 2012; Cornelis et al. 2013). Human and mouse provide a revealing contrast among hemochorial species. Mouse predominantly used post-K-Pg ERVs, suggesting that rodent hemochorial invasion has been substantially rebuilt from Cenozoic insertions. Human placentas uniquely integrated both pre- and post-K-Pg elements spanning ∼5–130 Mya. Because hemochorial placentation was likely present in the ancestral eutherian condition (Wildman et al. 2006; Elliot and Crespi 2009; Griffith et al. 2021), pre-K-Pg ERVs in human may preserve an older regulatory layer associated with deeply invasive trophoblast behavior, whereas post-K-Pg and primate-specific insertions may have further elaborated invasion and immune modulation during primate evolution. Human hemochorial placentation may therefore retain an ancestral invasive program while layering newer ERV-derived modules on top of it, whereas mouse hemochorial placentation appears to rely more heavily on a recently assembled post-K-Pg ERV toolkit.

Several limitations temper our conclusions. Our analyses rest on bulk, mid-gestation transcriptomes from two species per placental type, with goat represented by a single biological replicate and thus treated as illustrative rather than representative. Single-cell and multi-stage profiling will be required to resolve cell-type-specific and dynamic ERV activity. ERV insertion ages estimated from divergence to subfamily consensus are approximate, and proximity-based gene associations are correlative for all but the experimentally validated RLTR9A4-*Pappa2* pair. Finally, the repetitive nature of ERVs constrains locus-resolved chromatin analyses. Long-read and single-cell epigenomics, together with *in vivo* perturbation, will be essential to move from association to causation.

In summary, our cross-species analysis establishes ERVs as both convergent and lineage-specific regulators of placental development. ERV activity differs systematically among placental types, yet placentas of the same type can be supported by independently assembled repertoires that converge on shared subfamilies and gene programs. Deployment is organized around the K-Pg boundary and is shaped by placental type rather than the timing of viral colonization, while individual dominant loci rather than entire families execute the underlying regulatory programs. By linking the molecular turnover of endogenous retroviruses to the macroevolution of placental architecture, this work provides a framework for understanding how recurrent viral sequences have been domesticated to support placental growth and immune tolerance.

## Materials and methods

### Sample collection and ethics statement

Placental samples at middle gestation points of normal pregnant animals were obtained from the five mammalian species, including human (*Homo sapiens*), Chinese tree shrew (*Tupaia belangeri chinensis*), Beagle dog (*Canis lupus familiaris*), Shanghai Chongming White goat (*Capra hircus*) and Suziblack pig (*Sus scrofa domestica*). Human placenta at gestation of 14 week (n=1) were collected at Women’s Hospital, Zhejiang University, with informed maternal written consent and approval form the Women’s Hospital, Zhejiang University Ethics Committee (IRB-20250065-R). Placental samples from tree shrews were obtained at Kunming Institute of Zoology, Chinese Academy of Sciences, and sampling time point on day 25 of a 45-day gestation period (n = 3). Beagle dog placental samples were collected from a local veterinary hospital on day 40 of a 63-day gestation period (n = 3). Goat placental tissue was collected at Nanjing Zhushun Biotechnology Co., Ltd. on day 75 of a 150-day gestation period (n = 1). Pig placental samples were obtained from Taizhou Taihe Biotechnology Co., Ltd. between days 63 and 68 of a 114-day gestation period (n = 3). All samples were snap-frozen immediately in liquid nitrogen and stored at -80°C until further analysis. In addition, publicly available RNA-seq data (at 13-14 weeks of gestation) for human placentas (EMBL-EBI ArrayExpress accession number: E-MTAB-9203) (Prater et al. 2021), and RNA-seq (8-12 weeks) and ATAC-seq (E9.5) data for mouse (*Mus musculus*) placental tissues (GSE115055 and GSE120599) were also included in this analysis (Starks et al. 2019; Yi et al. 2019). Although our intention was to collect at least three placental samples from each species for RNA-seq and ATAC-seq experiments, losses during library construction and sequencing resulted in a final sample size of fewer than three in some species (supplementary tables S5).

All animal experiments and procedures were approved by the Zhejiang University Ethics Committee Institutional Review Board (ZJU20230191 and ZJU20240087), and followed the Guidelines of the Care and Use of Laboratory Animals in China.

### RNA-seq library construction

Total RNA was extracted from the placental tissues using Trizol Reagent (Invitrogen, Carlsbad, CA, USA) according to manual instruction. RNA integrity was qualified and quantified using a Nano Drop and Agilent 2100 bioanalyzer (Thermo Fisher Scientific, MA, USA). Purified mRNA was fragmented into small pieces with fragment buffer at appropriate temperature. Then, First-strand cDNA was generated in First Strand reaction system by PCR, and the second-strand cDNA was generated as well. The reaction product was purified by magnetic beads, afterwards, A-Tailing Mix and RNA Index Adapters were added by incubating to end repair. The cDNA fragments with adapters were amplified by PCR, and the products were purified by Ampure XP Beads. Library quality was validated on the Agilent Technologies 2100 bioanalyzer for quality control. The purified double-stranded DNA products were heat-denatured and circularized using splint oligonucleotides to generate single-stranded circular DNA (ssCir DNA). The final library was amplified by phi29 polymerase to generate DNA nanoballs (DNBs), each containing more than 300 copies of a single DNA molecule. DNBs were loaded onto patterned nanoarrays and sequenced on the DNBSEQ-T7 sequencing platform using a paired-end 150 bp strategy.

### ATAC-seq library construction

The ATAC-seq libraries were prepared according to standard protocols (Buenrostro et al. 2015). Briefly, placental tissues were dissected in ice-cold 1× phosphate-buffered saline (PBS), homogenized in cold lysis buffer, and filtered through a cell strainer to obtain single-cell suspensions. Nuclei were isolated by centrifugation and further purified using sucrose gradient ultracentrifugation. Purified nuclei were immediately subjected to Tn5 transposase-mediated tagmentation at 37 °C for 30 min. Following transposition, DNA fragments were PCR-amplified using indexed primers to generate sequencing libraries. Library fragment size distribution and concentration were assessed using the Agilent 2100 Bioanalyzer, Qubit™ dsDNA HS Assay Kit (Invitrogen, MA, USA), and quantitative PCR. Qualified libraries were sequenced on Illumina HiSeq X10, and the sequencing strategy was paired-end 150bp sequencing.

### RNA-seq processing and ERV quantification

The quality of the raw paired-end sequencing reads in both species was initially determined by FastQC (v0.11.9) (Andrews 2010). Adapter sequences and low-quality reads were trimmed using Fastp (v1.0.1) (Chen 2025). High-quality sequencing reads were aligned to human (GRCh38), mouse (GRCm39), tree shrew (TupChi_1.0), dog (ROS_Cfam_1.0), goat (ARS1.2) and pig (Sscrofa11.1) reference genomes using STAR (v2.7.11b) aligner (Dobin et al. 2013) (supplementary tables S4 and S5), allowing for a maximum of 100 multimapping loci (--outFilterMultimapNmax) and 100 anchors (--winAnchorMultimapNmax). After alignment, ERV quantification was performed using TEcount from the TEtranscripts (v2.2.3) (Jin et al. 2015) package in multi-mode (--mode). Aligned BAM files, along with gene annotation GTF files and repeat masker (RMSK) annotations, were used as input data for TEtranscripts. ERV subfamilies were identified using the family_id tag associated with ERVs in the RMSK file. The GTF and RMSK annotation files corresponding to the respective genomes were downloaded from the NCBI database (https://www.ncbi.nlm.nih.gov/). Additionally, we employed TElocal (v1.1.1) for single-location ERV identification to pinpoint specific loci of interest for ERV expression analysis (Jin et al. 2015). To ensure robust and reliable results, only ERVs with expression values calculated as fragments per kilobase of exon per million fragments mapped (FPKM) and with a minimum of three mapped reads were considered for downstream analysis. Following RepeatMasker/Repbase annotation, we use “group” to denote the four major ERV classes (ERV1, ERVK, ERVL, ERVL-MaLR), “subfamily” to denote individual Repbase consensus entries, and “copy/locus” to denote individual genomic insertions. In total, we identified 146 highly expressed ERV subfamilies, which collectively comprise 165 ERV copies (supplementary table S2).

### ATAC-seq analysis

Raw sequencing reads were initially assessed for quality using FastQC (v0.11.9). The Fastp (v1.0.1) software was used to remove adapters and low-quality sequences to obtain high quality clean reads. Trimmed reads were subsequently aligned to six mammalian genomes using Bowtie2 (v2.5.4) with default parameters (Langmead and Salzberg 2012). Reads mapping to the mitochondrial genome, as well as low-quality reads, were excluded using SAMtools (v1.19.2) (Li et al. 2009), and duplicated reads were removed using Picard (v3.0.0). Enriched regions (peaks) of accessible chromatin were identified using MACS2 (v2.2.9.1) with the --nomodel --shift -37 --extsize 73 -B --broad --keep-dup all settings (Zhang et al. 2008). Peaks were filtered with a q-value of less than 0.01, fold enrichment greater than 2, and less than 1 kb in width. These peaks were then merged across biological replicates to generate a consensus peak set for further analysis.

### Estimating the age of ERV

The age of each highly expressed ERV was estimated based on the sequence divergence (obtained from the RepeatMasker file) divided by the substitution rate. For the human and mouse genomes, we used the substitution rates of 2.20 × 10^−9^ and 4.50 × 10^−9^ respectively (International Human Genome Sequencing Consortium et al. 2001; Mouse Genome Sequencing Consortium 2002). For the other four species, reliable substitution rates were not available, so we instead used the yearly mutation rate as a proxy, which is often interchangeable with the substitution rate under Kimura’s neutral theory (Kimura 1968). Specifically, we applied the following mutation rates: 1.88 × 10^−9^ for the tree shrew, 3.89 × 10^−9^ for the goat, 8.64 × 10^−9^ for the pig, and 4.34 × 10^−9^ for the dog (Bergeron et al. 2023). This approach allowed us to estimate the evolutionary age of each ERV across species with different evolutionary histories, enabling comparative analysis of ERV activity and evolution.

### Phylogenetic analysis

To investigate the phylogeny of highly expressed ERVs, we performed phylogenetic inference based on the nucleotide sequences of ERVs from six mammalian species. Sequences shorter than 100nt were excluded to ensure reliable alignment. A total of 147 ERV sequences were aligned using ClustalW2 (v2.1) with default parameters (Larkin et al. 2007). Phylogenetic reconstruction was carried out using IQ-TREE (v2.3.6), with the best-fitting model estimated using the ModelFinder algorithm implemented in IQ-TREE (Nguyen et al. 2015). The model selected based on the Bayesian information criterion was TPM3u+F+G4, which was used for the final phylogenetic analysis.

### Transcription factor motif analyses

To identify transcription factors that may bind within ERV sequences, we conducted motif occurrence analysis on highly expressed ERV sequences using Find Individual Motif Occurrences (FIMO, v5.5.9) (Grant et al. 2011). Curated position weight matrices representing non-redundant core vertebrate transcription factor binding profiles were obtained from the JASPAR 2026 database (Ovek Baydar et al. 2026). Motif scanning was performed across the highly expressed ERV sequences, and motifs with an FDR-corrected P-value of < 0.05 were considered significantly enriched. This analysis allowed us to identify potential TF binding sites within the ERVs, shedding light on the regulatory mechanisms that may govern their expression in different species.

### HCR-FISH and imaging

We performed hybridization chain reaction fluorescence in situ hybridization (HCR-FISH) to visualize the spatial distribution of the candidate genes on the placental sections of timed-pregnant rats (Hangzhou Hans Biotechnology Co., Ltd.) at the three developmental stages of E12.5, E15.5 and E18.5. The fresh timed-pregnant rats placentas were encapsulated in OCT, and the samples were cut into sections with a thickness of 12 µm using a cryostat (LEICA CM1950, Germany). The procedure was based on fresh-frozen and fixed-frozen tissue sections v3.0 protocol. Custom-designed probe sets targeting Pappa2 transcripts were hybridized to the placental sections, followed by signal amplification with fluorophore-labeled hairpins. Tissues were co-stained with marker genes (Krt8) for reference. To ensure the authenticity of the fluorescence signal, after the staining process was completed, we used the Vector® TrueVIEW® Autofluorescence Quenching Kit (Vector Laboratories, USA) to remove the intrinsic fluorescence of the samples. Before imaging, the slides were sealed with VECTASHIELD Antifade Mounting Medium with DAPI (Vector Laboratories, USA).

The fluorescence signals of the slices were collected using LSM 880 with AiryScan (ZEISS, Germany). Images were collected at room temperature using a 10 x 0.4 NA objective lens using appropriate laser excitation on an LSM 880 laser-scanning confocal microscope. The detector gain was first optimized by sampling various regions of the coverslip and then fixed for each specified channel. Once set, the detector gain value was kept constant throughout the image acquisition process. Images were analyzed using Zeiss LSM Image Examiner software.

### Quantitative PCR analysis

we took fresh placental tissues from three periods of timed-pregnant rats development: E12.5, E15.5 and E18.5. Total RNA was extracted from the placental tissues using the FastPure® Cell/Tissue Total RNA Isolation Kit V2 (Vazyme, China). RNA quality was assessed by agarose gel electrophoresis and NanoDrop spectrophotometry. 500 ng of RNA from each sample was used for genomic DNA removal, q-PCR reactions were carried out using one Step RT-qPCR SYBR Green Kit (Vazyme, China) on a qTOWER³G Real-Time PCR system (Analytik Jena AG, Germany). Each reaction contained 10 µL SYBR Mix, 0.4 µL of each primer (10 µM), 1 µL of RNA template, and nuclease free water to a final volume of 20 µL. Thermal cycling conditions were as follows: 95 °C for 15 min, 95 °C for 1 min, followed by 41 cycles of 95 °C for 10 s and 60 °C for 30 s. The expression levels of Pappa2 and RLTR9A4 were normalized against the internal reference gene (*Rps20*), and relative expression was calculated using the 2^(−ΔΔCt) method.

### Dual-luciferase reporter assay

Human Embryonic Kidney 293T cell lines (HEK-293T) were maintained at 37 °C in an incubator with a humidified atmosphere of 5 % CO2. The fragment of RLTR9A4 (385 bp) was chemically synthesized and digested with KpnI and HindIII. The target DNA fragment was cloned to the pGL3-promoter vector (tsingke, China). Cells were prepared in 48-well plates and the pGL3-RLTR9A4-Promoter and pGL3-Promoter co-transfected with pRL-TK vector (tsingke, China) to cells using Lipofectamine 3000 reagent (Invitrogen, USA), with pGL3-Basic empty vector as a control. Forty-eight hours after transfection, a luciferase reporter assay was conducted to measure potential Enhanced activity using the Dual-Luciferase Reporter Assay System (E1910, Promega, USA). Firefly and Renilla luciferase activities were measured using a Varioskan ALF multiscan spectrum (Thermo Fisher Scientific, USA). The Firefly/Renilla signal ratios were recorded as relative luciferase activity. Using GraphPad Prism software, a statistical analysis was then performed with the t-test between the pGL3-Basic, pGL3-RLTR9A4-Promoter and pGL3-Promoter groups.

## Acknowledgments

We thank Dan Zhang and Ruixue Chen for the sampling help. We thank Dan Yang from the Core Facilities, Zhejiang University School of Medicine for their technical support. And we also acknowledge the Information Technology Center of Zhejiang University and China Mobile Zhejiang Co., Ltd (Hangzhou Branch) for providing the computation resource.

## Author contributions

X. B., X. L. and G. Z. conceived this work. Y.L and X.L. participated in sampling collection, extraction, library preparation and sequencing. X. B. analyzed the data. J.L. Y.S. and X.L.designed and performed the experiments. X. B., X.L., J.L. and G.Z. wrote the initial draft of the manuscript with input from all co-authors. X. B., X.L. and G.Z. supervised this project.

## Supplementary material

Supplementary material is available at xxx online.

## Funding

This work was supported by the National Key Research and Development Program of China (No. 2024YFA1802500 to G.Z.), the National Natural Science Foundation of China (grant no. 32300344 to X.L.), Fundamental and Interdisciplinary Disciplines Breakthrough Plan of the Ministry of Education of China (No. JYB2025XDXM508 to G.Z.), the New Cornerstone Science Foundation through the XPLORER PRIZE and the K.C. Wong Education Foundation to G.Z. and the Postdoctoral Fellowship Program and China Postdoctoral Science Foundation under grant nos. 2023M743037 and GZB20230649 to X.L.

## Conflicts of interest

The authors declare no competing interests.

## Data availability

The RNA-seq datasets are available under the accession number (*PENDING*) and ATAC-seq datasets are available under the accession number (*PENDING*). All raw sequence data is available online through NCBI Bioproject (*PENDING*).

## Code availability

The repository containing the custom scripts used for analyses is available at GitHub (*PENDING*). Details of software versions and parameters used, when different from default, are indicated in the Methods section.

## Supplementary Figures

**Figure. S1.**
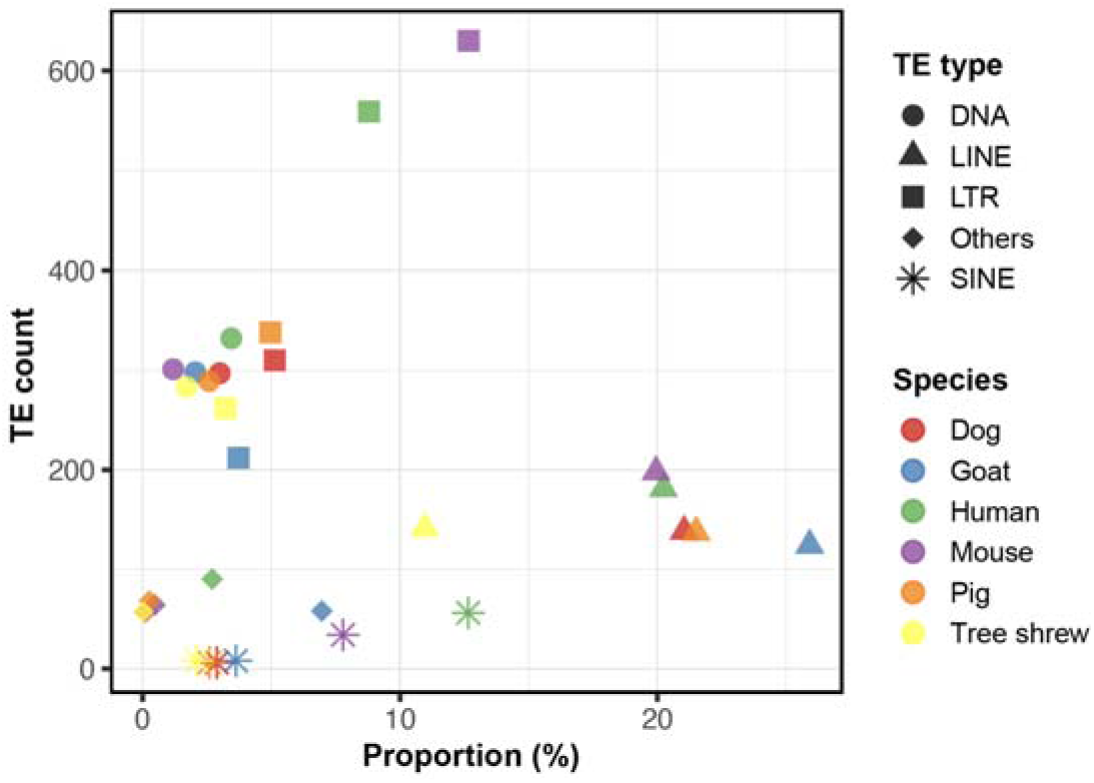
Proportional composition of transposable elements across six mammalian species. Proportion of each TE group (DNA, LINE, SINE, LTR, others) in genomes of human, mouse, dog, tree shrew, pig, and goat.

**Figure. S2.**
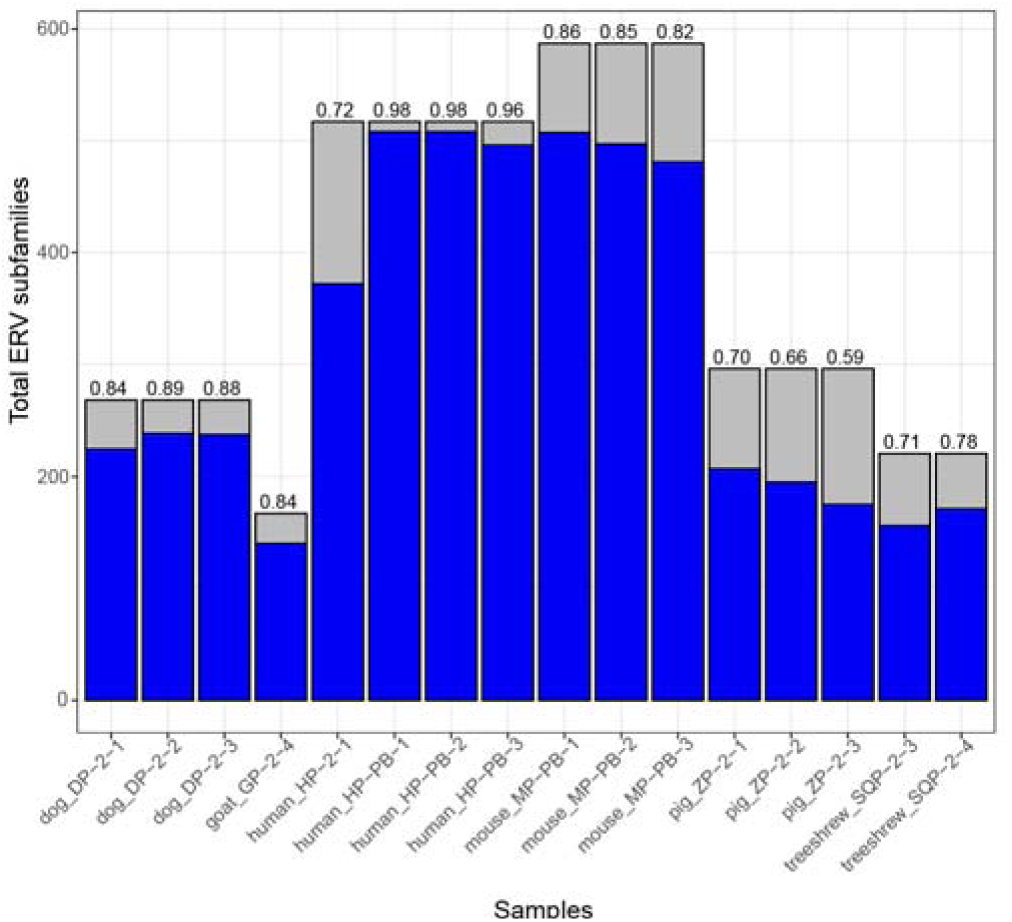
Widespread transcriptional activation of ERV families in mammalian placentas at mid-gestation. The horizontal axis represents biological replicates of placental tissues from each species. The vertical axis indicates the total number of annotated ERV families identified in each mammalian genome. The blue-filled region within each bar denotes the proportion of transcriptionally activated ERV families, demonstrating pervasive ERV activation during the mid-gestation stage across diverse mammalian placentas.

**Figure. S3.**
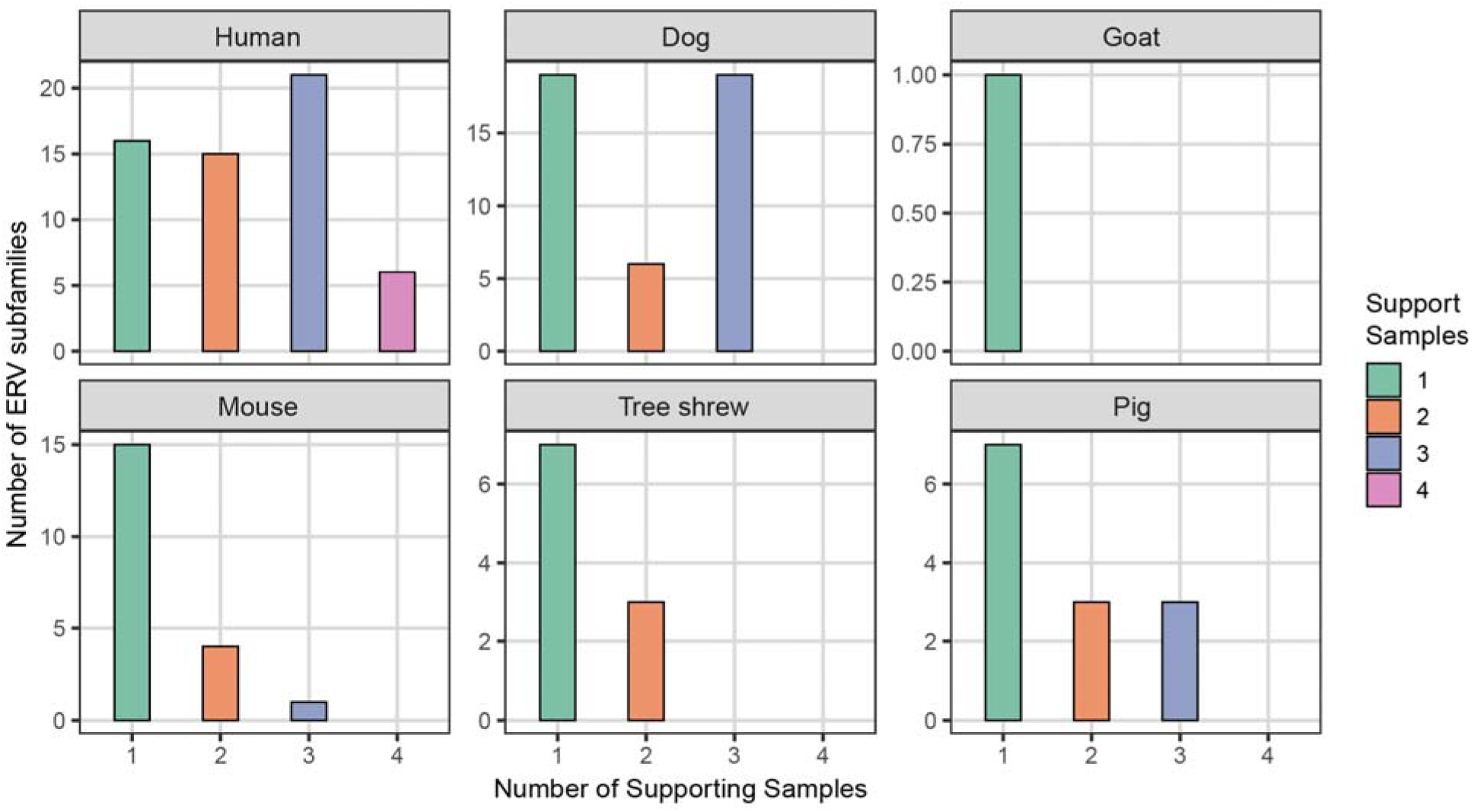
Reproducibility of 146 highly expressed ERVs across biological replicates. The horizontal axis denotes the number of biological replicates supporting the high-expression status of individual ERV families, whereas the vertical axis represents the total count of highly expressed ERVs corresponding to each replicate support level. The quantitative distribution illustrates the robust detection of dominant placental ERVs across replicate samples, verifying the reliability and stability of the identified ERV transcriptional landscape in mammalian placentas.

**Figure S4.**
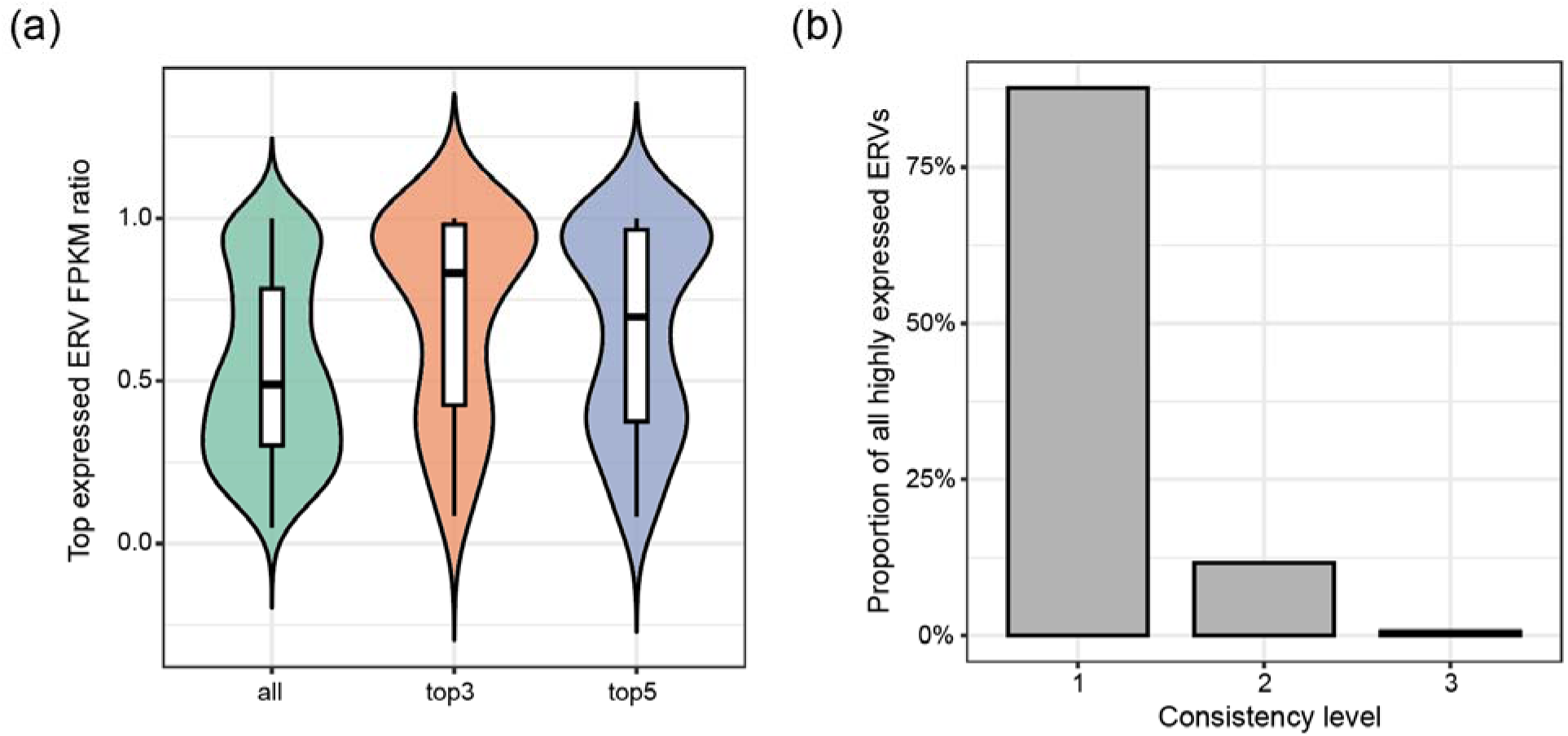
Single-locus dominance governs the transcriptional activity of placental ERV subfamilies. (a) The proportional contribution of the dominant single copy to the overall expression of its ERV subfamily. Highly expressed ERV subfamilies were classified into three groups: all highly expressed ERVs, the top 3 highest-expressing ERV subfamilies, and the top 5 highest-expressing ERV subfamilies. (b) The consistency distribution of dominant copy across biological replicates for all highly expressed ERV subfamilies. The x-axis indicates the consistency level of the most activated ERV loci across replicate samples, where a value of 1 represents complete consistency, namely that transcriptional activation is stably restricted to a same genomic copy across all biological replicates.

**Figure. S5.**
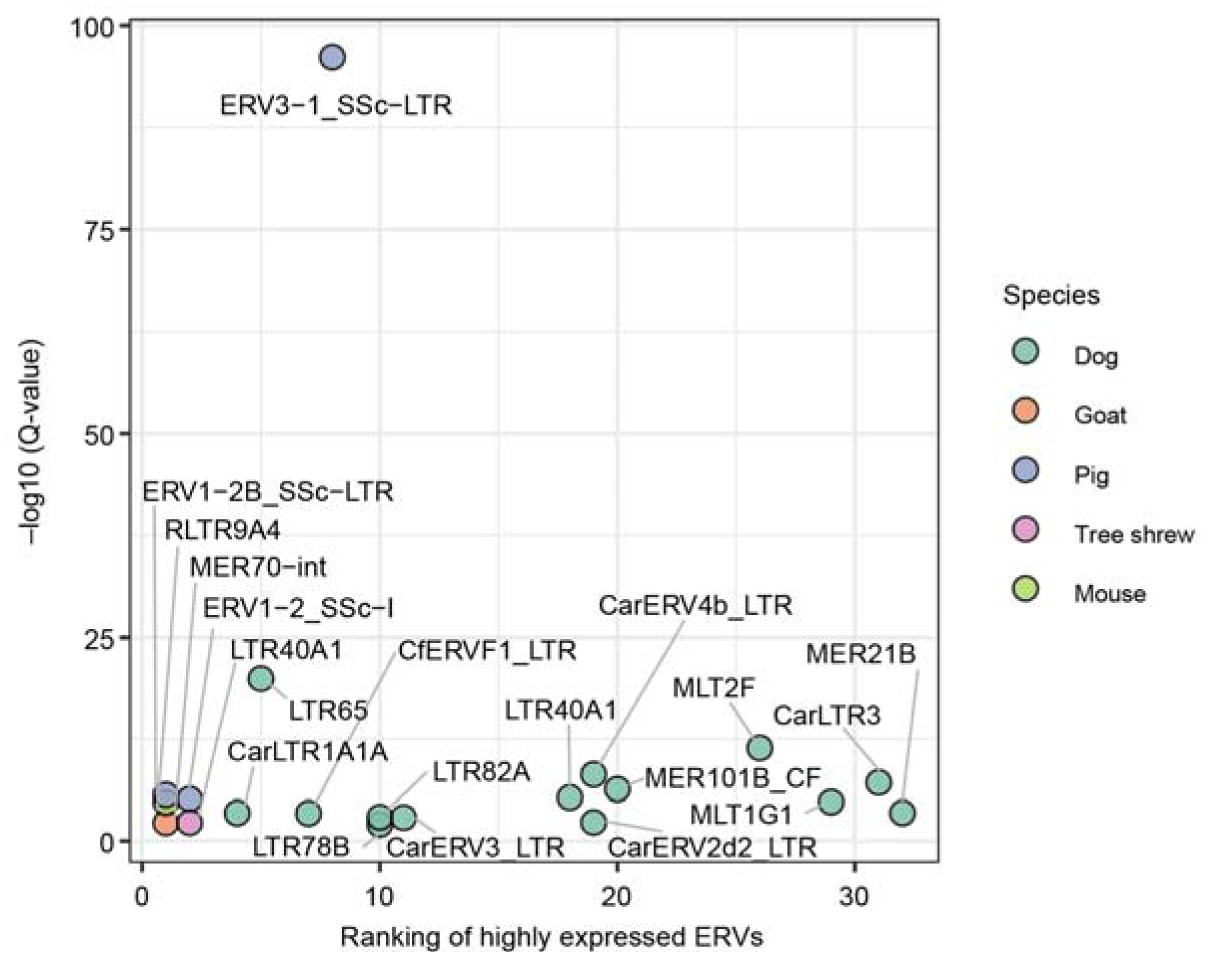
Chromatin accessibility at highly expressed ERV loci. Highly accessible ERVs correspond to top-ranked expression elements. The x-axis denotes the ranking of highly expressed ERVs, which is determined by each ERV’s expression level among all highly expressed ERVs. Peaks with a q-value of less than 0.01, fold enrichment greater than 2, and less than 1 kb in width were kept.

**Figure S6.**
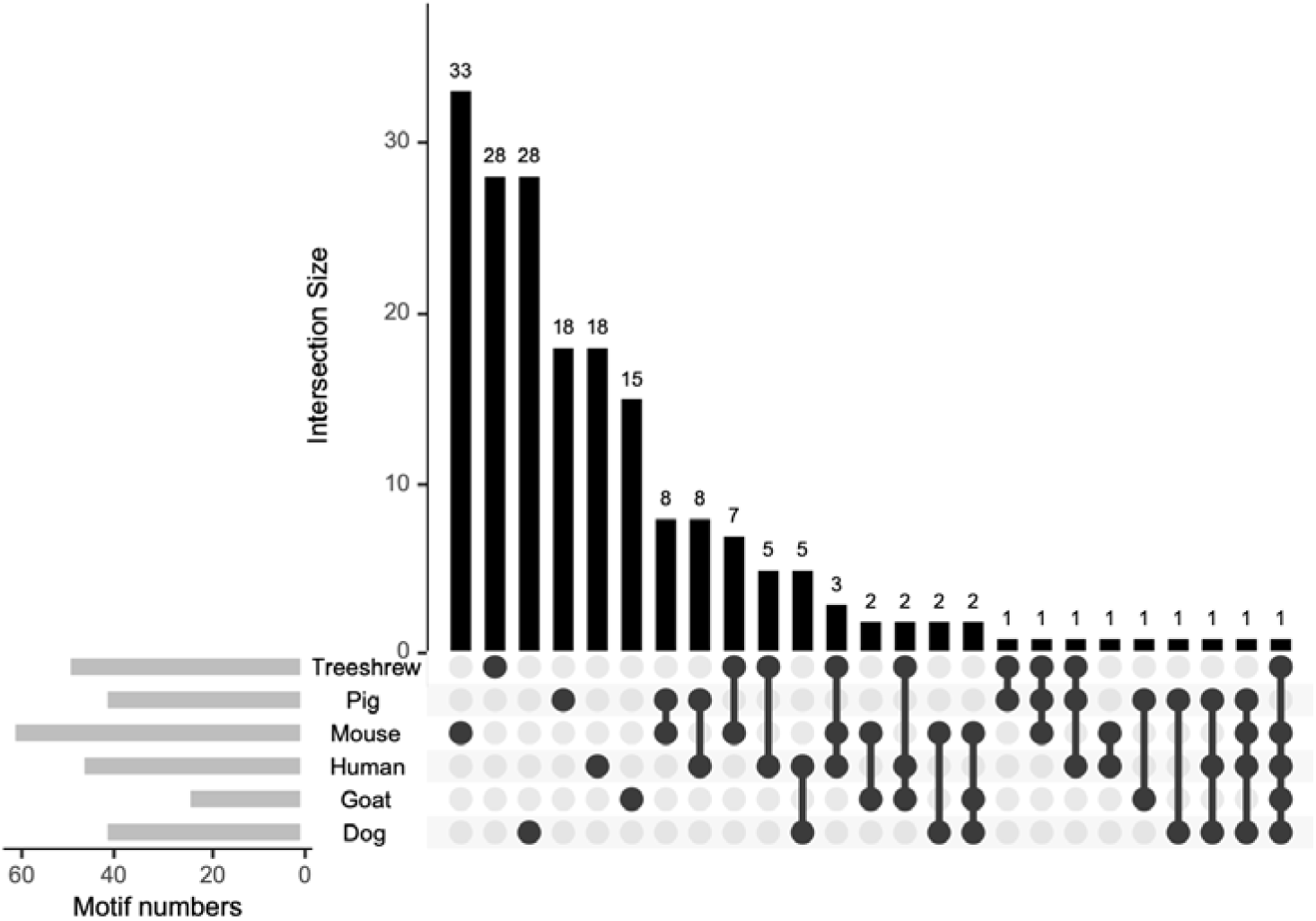
Cross-species distribution of TF binding motifs enriched in highly expressed ERVs. Horizontal bar plot shows the total number of TF binding motifs enriched in highly expressed ERVs across different species. Individual dots mark motifs unique to a single species, and linked dot combinations represent motifs shared by two or more species. Each vertical bar quantifies the total number of motifs in the corresponding group, including species-specific motifs and overlapping motifs present across multiple species.

**Figure S7.**
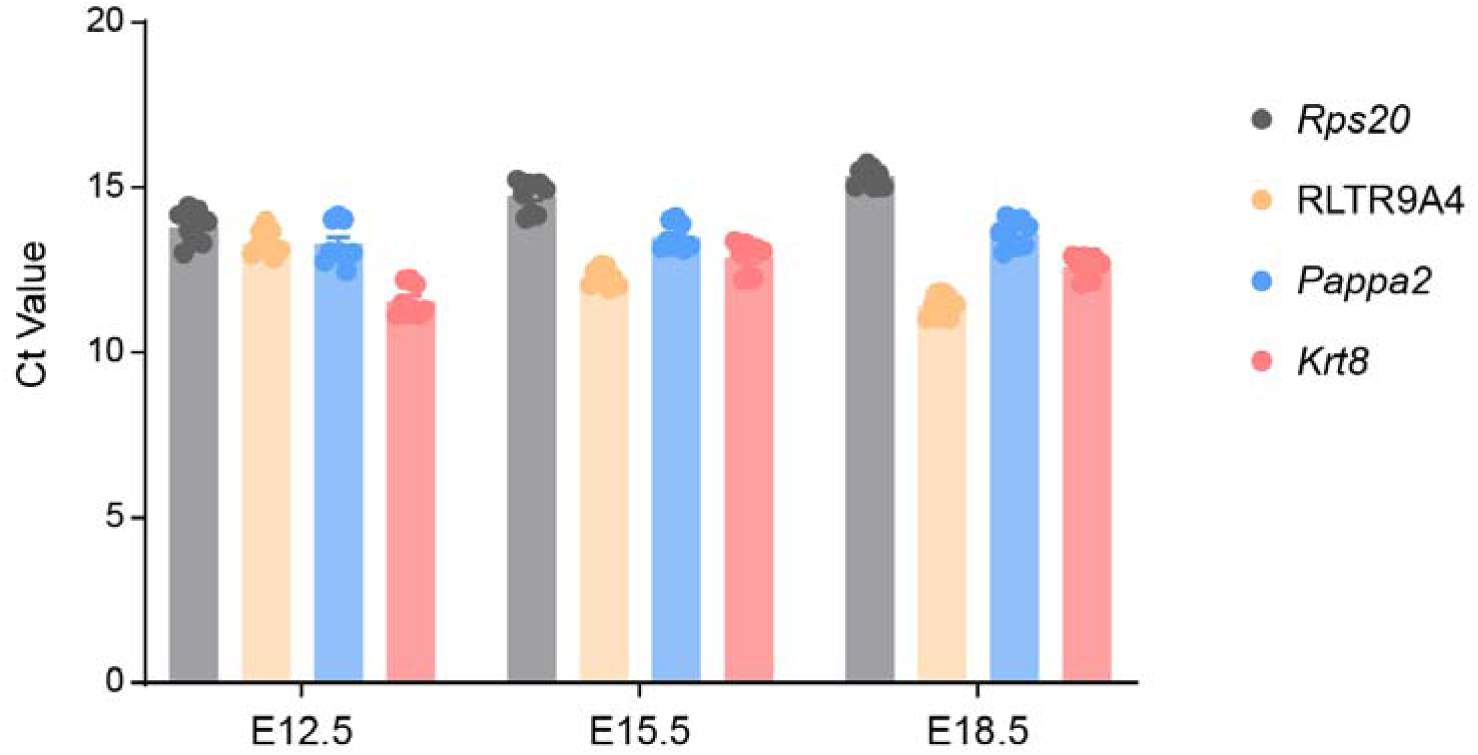
Stage-dependent qPCR profiling of Ct values in rat placental tissues. Cycle threshold (Ct) values measured by qPCR in rat placentas across three embryonic developmental stages (E12.5, E15.5 and E18.5). *Rps20* served as the housekeeping gene for sample calibration. Each time point displays Ct values for *Rps20*, the ERV locus RLTR9A4, and two placental-expressed genes *Pappa2* and *Krt8*.

**Figure S8.**
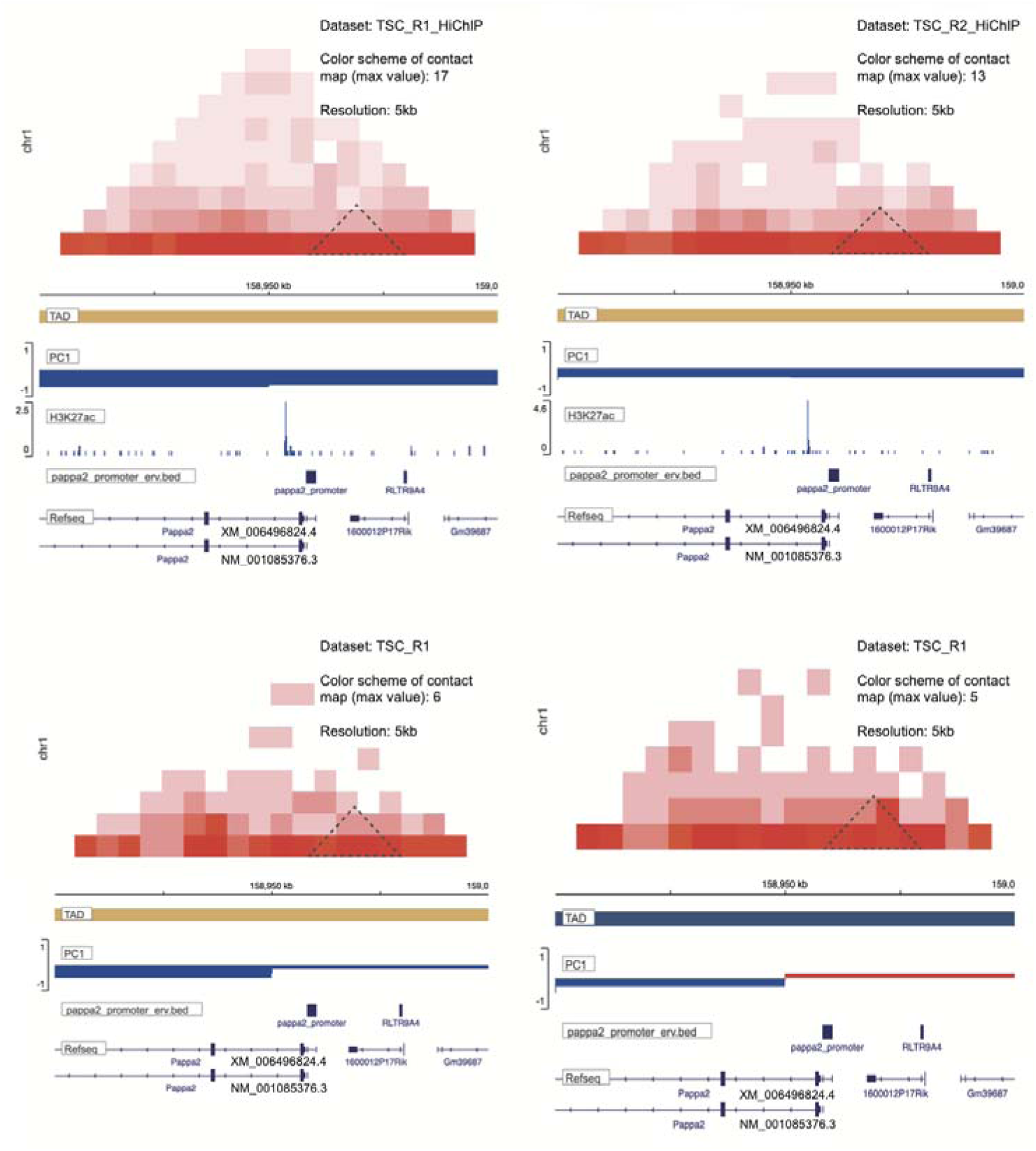
Topologically associating domain (TAD) organization linking RLTR9A4 and Pappa2 in mouse trophoblast stem cells. Hi-C contact heatmap at 5 kb resolution from mouse trophoblast stem (TS) cells, depicting the TAD that harbors the endogenous retrovirus element RLTR9A4 and its adjacent gene Pappa2. Red-shaded blocks represent normalized chromatin interaction frequency, with color intensity reflecting the strength of local chromatin contacts. The black triangular region marks the putative cis-interaction zone between RLTR9A4 and *Pappa2*. Hi-C data were obtained from the 3D Genome Browser 2.0 (https://3dgenome.fsm.northwestern.edu/).

## Notes

### Competing Interest Statement

The authors have declared no competing interest.

